# Learning Conformational Free-Energy Differences from Short Multitemperature Molecular Dynamics Simulations

**DOI:** 10.64898/2026.12.15.774273

**Authors:** Alexander Zhilkin, Liad Habot, Dan Mendels

## Abstract

Free-energy differences between conformational states govern biomolecular stability and functionality, yet their accurate estimation often requires extensive conformational sampling. Here, we investigate whether exploiting conformational fluctuations sampled by short molecular dynamics (MD) trajectories across multiple temperatures can improve the accuracy and data efficiency of free-energy predictions. We introduce MT-dG, a machine learning framework that learns representations of molecular conformations from unlabeled trajectory frames and relates their fluctuations to reference free-energy differences. Using the peptide CLN025 and its 37 point mutants as a test case, we demonstrate that incorporating information from short MD trajectories substantially improves predictions of folding stability relative to those based on static structures alone. Distributing a fixed simulation budget of 200 ns per peptide across ten temperatures further increased the mean predictive *R*^2^ from 0.476 to 0.737, even when training labels were available only at the target temperature. Without large-scale pretraining on other proteins, MT-dG achieved the lowest observed mean absolute error across three benchmark comparisons with established stability predictors. These findings highlight the potential of exploiting the temperature dependence of conformational fluctuations for data-efficient free-energy prediction and the rational design of biomolecules with targeted relative conformational stabilities.

## 1 Introduction

Controlling the relative stability of different conformational states is central to engineering biomolecular functionality.^1^ Tailoring the molecular free-energy landscape, which encodes these relative stabilities, thus provides a route toward rational molecular design.^2–4^ Specifically, the equilibrium populations of two conformational states, *A* and *B*, are related to their free-energy difference by *G_A_ − G_B_* = *−k*_B_*T* ln(*P_A_/P_B_*). Because transitions between these states are often rare, estimating their equilibrium populations from direct molecular dynamics (MD) simulations requires extensive sampling.^5^ The computational cost can become prohibitive, a problem that is further exacerbated in high-throughput studies aimed at systematically assessing how molecular modifications shift these populations.

To address these sampling limitations, enhanced sampling and free-energy calculation methods such as umbrella sampling,^6^ metadynamics,^7^ OPES,^8^ thermodynamic integration,^9^ and replica exchange^10^ can substantially reduce the associated computational costs. Nevertheless, their effectiveness remains highly system-dependent, and achieving convergence can still require considerable methodological expertise, human effort, and computational resources.^11^

To alleviate the computational burden associated with extensive conformational sampling, empirical approaches, such as FoldX^12^ and Rosetta,^13^ employ physically motivated and empirically parametrized energy functions to rapidly estimate mutation-induced changes in protein stability.^14^ More recently, considerable efforts have been devoted to developing machine learning predictors of protein folding stability directly from molecular structures or sequences. For instance, ThermoMPNN^15^ and RaSP^16^ predict mutation-induced changes in folding stability from a reference structure, whereas PROSTATA relies solely on sequence information.^17^ For the prediction of absolute folding stability, ESMtherm uses sequence-based representations,^18^ while IFUM combines structural information with statistical modeling of folded and unfolded conformational ensembles.^19^ Moving beyond the specific problem of folding stability, recent generative approaches have sought to directly model equilibrium conformational ensembles. For example, BioEmu generates conformational ensembles from sequence, enabling the estimation of relative free energies from the resulting state populations.^20^

Despite these advances, accurately predicting how point mutations alter the relative stability of a biomolecule’s conformational states remains challenging.^21^ Recent studies have demonstrated the utility of incorporating conformational dynamics into computational approaches for predicting and interpreting the effects of mutations.^22^ Short molecular dynamics (MD) simulations may offer a complementary source of physical information by sampling conformational fluctuations in the vicinity of selected reference structures. Motivated by this possibility, we explore whether the thermodynamic information encoded in these fluctuations can be leveraged to develop a more data-efficient framework for predicting free-energy differences between conformational states, potentially reducing the need for experimentally or computationally determined free-energy differences during training.

In our recent work, we explored this direction by applying CV-FEST,^2,3^ an approach that exploits collective variables to guide the engineering of molecular free-energy landscapes. Specifically, we employed harmonic linear discriminant analysis (HLDA)^23–26^ to construct the assisting collective variables, given its ability to derive them from short, unbiased MD trajectories. For each mutation, predictions relied exclusively on information extracted from short ordinary trajectories of the wild-type (WT) and the corresponding mutant, without requiring additional training data. The resulting descriptors showed strong correlations with mutation-induced changes in both peptide stability^27^ and transition kinetics.^28^

Building on these findings, we introduce MT-dG (multitemperature free-energy prediction), an approach that leverages conformational fluctuations sampled at multiple temperatures to predict free-energy differences between conformational states. Using the folding of CLN025 and its point mutants as a test case, we investigate whether predictive accuracy improves by progressively enriching structural representations with indirect information about the underlying free-energy landscape, derived from conformational fluctuations sampled first at a single temperature and then at multiple temperatures. Throughout, the input to MT-dG is constructed exclusively from geometric information and the system’s potential energy, without explicit sequence or residue-property descriptors.

For CLN025 and its point mutants, models incorporating short MD trajectories predicted folding free energies substantially more accurately than those relying on a single structure per peptide. For a fixed total simulation time per peptide, distributing the trajectories across multiple temperatures further improved predictive accuracy. These findings highlight the potential of exploiting the physical information encoded in multitemperature conformational fluctuations to improve both the accuracy and data efficiency of free-energy predictions.

## 2 Methods

### 2.1 Predicting free-energy differences from short simulations

MT-dG predicts the free-energy difference between two conformational states at a target temperature. The model is trained in two stages. In the first stage, an autoencoder (AE)^29^ is trained to reconstruct molecular configurations sampled during short MD trajectories, represented by frame descriptors comprising 28 distances between the geometric centers of residue backbones, 34 torsions, eight bend angles, and the potential energy of the entire solvated system (Figure 1a). The AE training dataset includes trajectories initialized in both the folded and unfolded states of the peptides and sampled at different temperatures.

**Figure 1:**
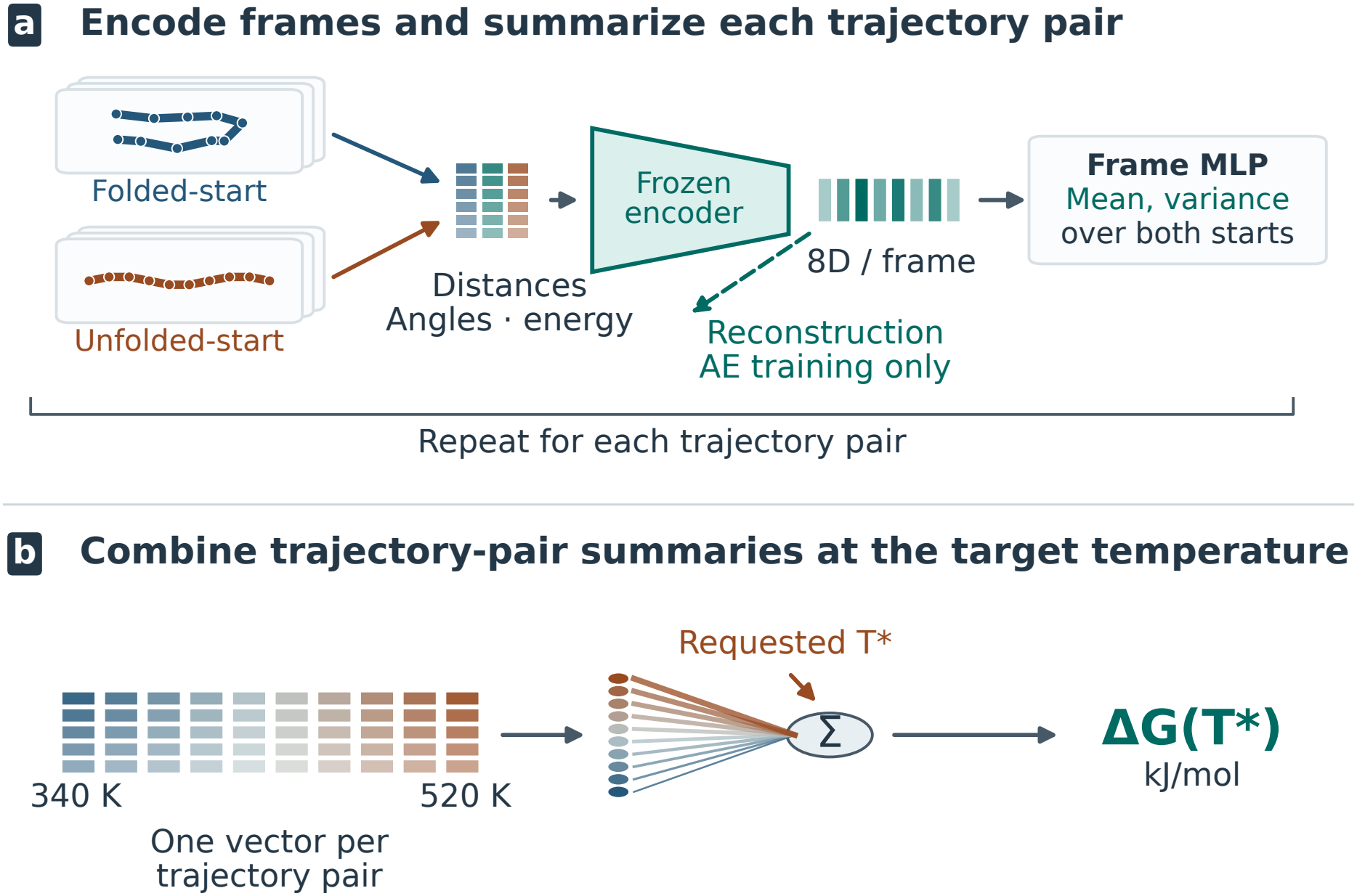
MT-dG architecture. Training proceeds in two stages. First, an autoencoder learns an eight-dimensional representation of molecular configurations by reconstructing frames sampled from short MD trajectories initialized in the two conformational states at different temperatures. The autoencoder is then frozen, and the predictor is trained using reference folding free energies, Δ*G*. For each trajectory pair, the means and variances of the frame-level features learned by the predictor are combined into a single representation. Temperature-conditioned attention then integrates these representations across simulation temperatures to predict the free-energy difference, Δ*G*(*T ^∗^*), at the target temperature *T ^∗^*. Peptide illustrations and attention weights are schematic.

In the second stage, the latent representations generated by the trained autoencoder are used as inputs to a neural network predictor. For a given peptide, the predictor processes MD trajectories sampled at either a single temperature or multiple temperatures to estimate the folding free energy, Δ*G* = *G*_folded_ *− G*_unfolded_, at a target temperature *T ^∗^* (Figure 1b).

At each simulation temperature, the eight latent coordinates of each frame, together with the temperature, are passed through a multilayer perceptron (MLP) to obtain a set of learned features. For each feature, we compute its mean and variance over all frames pooled from two trajectories initialized in the folded and extended conformations, respectively, assigning equal weight to each frame. These statistics constitute the representation of a trajectory pair at a given temperature. In Figure 2a,b, both the single-temperature and multitemperature trajectory models use ten such representations per peptide. The single-temperature model uses ten folded/extended trajectory pairs at the target temperature, whereas the multitemperature model uses one pair at each of ten different temperatures.

**Figure 2:**
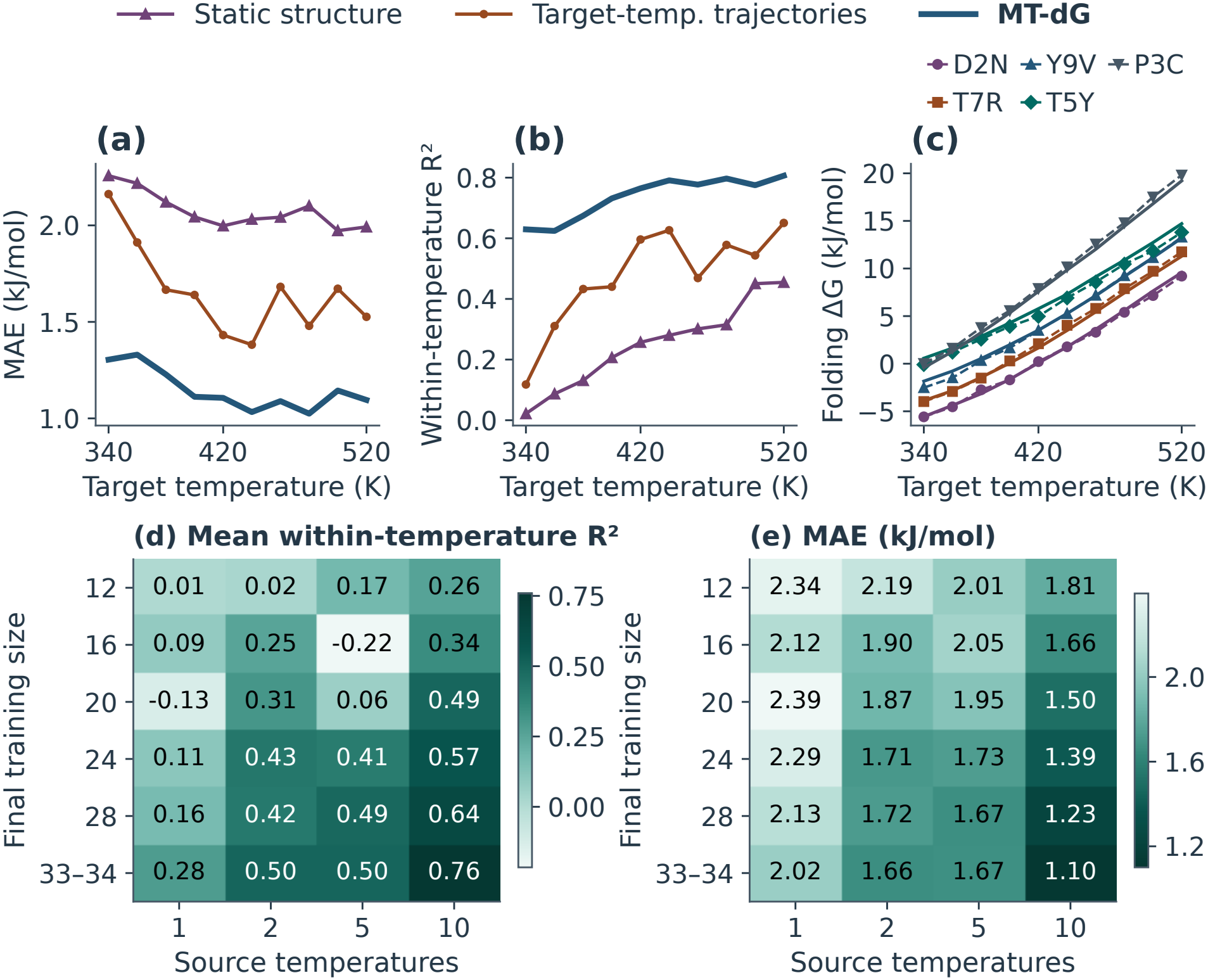
Prediction accuracy and data requirements. (a,b) MAE and within-temperature *R*^2^ using target-temperature labels. Purple triangles show one energy-minimized folded structure per peptide, reused at every target. Rust circles show ten folded/extended trajectory pairs sampled at the target temperature, and the bold blue line shows MT-dG using multitemperature trajectories. All trajectory models used 200 ns per peptide. SI Section 2.4 reports paired 95% bootstrap intervals for the differences between models. (c) Reference (solid) and predicted (dashed with markers) Δ*G*(*T*) for five held-out mutants (D2N, T7R, Y9V, T5Y, and P3C). Each prediction uses the multitemperature model trained on labels at that target. (d,e) Mean scores across ten target temperatures by source temperature count and final training size, including eight validation peptides. These models used labels at all ten temperatures and nested sets of simulation temperatures: 340 K; 340/520 K; 340/380/420/460/520 K; and all ten temperatures.

The temperature-specific representations are subsequently aggregated using attention pooling,^30^ which computes a weighted average with attention weights conditioned on the target temperature *T ^∗^*. The resulting representation, together with *T ^∗^*, is used to predict the corresponding folding free energy, Δ*G*(*T ^∗^*). The predictor is trained using reference Δ*G* values, either at a single target temperature or across multiple temperatures. These reference values were obtained from parallel tempering MD simulations performed in our previous work.^27^

## 3 Results

We evaluated MT-dG on the peptide CLN025 (YYDPETGTWY)^31^ and 37 point mutants spanning seven sites (Y0, D2, P3, E4, T5, T7 and Y9). We number residues from zero, starting at the N-terminus. For the ten target temperatures ranging from 340 to 520 K, we used reference folding free energies from parallel tempering MD simulations, interpolating between reference temperatures where needed.^27^ To assess generalization to unseen mutants, we held out all data for each test mutant across all ten temperatures. First, we compared predictions from a single energy-minimized folded structure per peptide with predictions from short trajectories started from folded and extended conformations at the target temperature. The static model gave a mean within-temperature *R*^2^ of 0.250 and an MAE of 2.078 kJ mol*^−^*^1^. With 200 ns of trajectories sampled at the target temperature, mean *R*^2^ rose to 0.476 and MAE fell to 1.655 kJ mol*^−^*^1^ (Figure 2a,b and Supporting Information (SI) Section 2.1).

Next, we asked whether an equal budget of 200 ns per peptide would be more informative if spread across temperatures. With labels only at the target temperature, spreading the same 200 ns of simulation across ten temperatures raised mean within-temperature *R*^2^ from 0.476 to 0.737. The improvement in *R*^2^ held at every target temperature, and MAE fell from 1.655 to 1.147 kJ mol*^−^*^1^ (Figure 2a,b). Once those trajectories were available, adding training labels at the other nine temperatures yielded only a modest further increase, to *R*^2^ = 0.759 (Figure S2). With target-temperature labels alone, MT-dG also accurately reproduced the temperature dependence of folding stability for previously unseen mutants. Comparing predicted and reference Δ*G*(*T*) curves across the ten temperatures gave a mean within-mutant *R*^2^ of 0.895 across all 37 held-out point mutants (Figure 2c).

To systematically assess the benefits of multitemperature sampling, we examined the effect of distributing a fixed simulation time across different temperatures while varying the number of labeled peptides (Figure 2d,e). Each cell in the presented heat maps corresponds to a model trained simultaneously on reference labels at all ten target temperatures for each peptide in the training set. The horizontal axis indicates the number of distinct simulation temperatures used to generate trajectories for each peptide. At every training size, sampling all ten temperatures gave the highest mean within-temperature *R*^2^ and the lowest MAE.

The trajectory-based models exploit several types of information about the free-energy landscapes governing the relative folding stability of the peptides. These include fluctuations in peptide geometry and potential energy, their dependence on the simulation temperature, and their variation among mutants. We next investigated which of these sources of information contribute most to predictive accuracy and how much of this information can be exploited when fewer labeled peptides are available. We began by comparing predictions based on trajectories initialized in the folded conformation alone, the extended conformation alone, and both conformations together.

For these comparisons of starting conformations, we used labels at all ten temperatures. At a fixed simulation time of 200 ns per peptide, using both folded and unfolded starts gave a mean within-temperature *R*^2^ of 0.759. Folded starts alone reached 0.711, whereas unfolded starts alone reached 0.506 (Table S2). Interestingly, trajectories initialized exclusively in either the folded or unfolded state retained much of the predictive accuracy, whereas sampling both starting conformations yielded the most accurate predictions. Removing the potential energy and retaining all distances and angles lowered mean *R*^2^ from 0.759 to 0.673 (Table S1).

In the regime of very limited labeled data, we next tested whether constructing the training set by selecting one substitution at each of the seven sites before adding an eighth mutant improved generalization relative to random selection of training mutants. Each training set comprised eight labeled mutants with reference Δ*G* values at all ten temperatures (80 values in total). We used six mutants for training and two for validation before refitting the predictor on all eight. All draws used the same AE, pretrained on unlabeled trajectories from WT and all 37 point mutants, including peptides held out from supervised training. Because obtaining the reference labels constitutes by far the most computationally expensive component of training data generation, pretraining the AE on short trajectories of unlabeled mutants did not substantially increase the overall computational cost of data generation.

Across 24 draws, site-balanced selection increased the mean held-out *R*^2^ from 0.096 to 0.294 and reduced the MAE from 2.23 to 1.87 kJ mol*^−^*^1^ relative to random selection. Within each draw, both strategies were evaluated on the same set of 20–24 held-out peptides, including WT. These results indicate that meaningful predictions can be obtained even with a small labeled dataset and that ensuring coverage of all seven mutation sites improves predictive accuracy relative to random selection.

### Comparison with published stability predictors

We compared MT-dG with published predictors on two tasks at 340 K. For the folding free energies of WT and the 37 point mutants (Δ*G*), we compared MT-dG with IFUM.^19^ For the change in folding free energy of each mutant relative to WT (ΔΔ*G*), we compared it with ThermoMPNN,^15^ RaSP,^16^ and PROSTATA.^17^ The published predictors received explicit sequence or mutation information for CLN025, whereas MT-dG used trajectory-derived geometry and potential energy. Several of these predictors also rely on large-scale pretraining. For example, PROSTATA^17^ uses representations from ESM-2, a protein language model pretrained on approximately 65 million protein sequences.^32^ With training labels restricted to 340 K, MT-dG gave the lowest observed MAE for both Δ*G* and ΔΔ*G* (Table 1). For ΔΔ*G*, the MAE was 1.250 kJ mol*^−^*^1^ for MT-dG and 1.615 kJ mol*^−^*^1^ for fine-tuned PROSTATA, the closest comparator.

**Table 1:** Comparison with published protein-stability predictors. Bold values indicate the MAE of MT-dG. The 340 K comparisons used only 340 K reference labels for training. Full protocols, scores and paired differences are in Supporting Information Section 4.

| Method | MAE (kJ mol<sup>−1</sup>) |
|---|---|
| **340 K, Folding** Δ*G* |  |
| MT-dG | **1.30** |
| IFUM, fine-tuned | 2.26 |
| IFUM, fresh task weights | 4.01 |
| **340 K, Mutation** ΔΔ*G* |  |
| MT-dG | **1.25** |
| PROSTATA, notebook | 1.61 |
| PROSTATA, end-to-end | 1.67 |
| RaSP, locally trained | 1.90 |
| ThermoMPNN, fresh task weights | 1.95 |
| ThermoMPNN, fine-tuned | 2.00 |
| **300 K, Mutation** ΔΔ*G* **(extrapolated)** |  |
| MT-dG | **1.49** |
| PROSTATA, notebook | 1.69 |
| PROSTATA, end-to-end | 1.79 |
| RaSP, locally trained | 2.04 |
| PROSTATA, released | 2.96 |
| FoldX | 3.33 |
| RaSP, released | 3.40 |
| Rosetta Cartesian-ddG | 4.01 |

The benefit of fine-tuning depended on the predictor. With the pretrained feature encoders frozen, initializing the IFUM task network from its released weights reduced the MAE for Δ*G* from 4.01 to 2.26 kJ mol*^−^*^1^ compared with training the task network from scratch. For ThermoMPNN, the two approaches gave similar MAEs for ΔΔ*G* (1.95 kJ mol*^−^*^1^ from scratch and 2.00 kJ mol*^−^*^1^ with fine-tuning). We also extended the mutation-effect comparison to 300 K by extrapolating the reference folding free-energy curves for WT and each mutant below the sampled temperature range (SI Section 4.4). This comparison included the released versions of PROSTATA and RaSP, as well as FoldX^12^ and the Rosetta^13^ Cartesian-ddG protocol.^33^ As at 340 K, MT-dG and fine-tuned PROSTATA gave the two lowest observed MAEs (1.49 and 1.69 kJ mol*^−^*^1^, respectively; Table 1). Details of the training protocols and reference-fit sensitivity are given in SI Section 4.

Comparing these predictors on equal terms is challenging. Several were developed for predictions near room temperature, and the original studies differed in the prediction tasks, the range of proteins considered and the benchmarks used. To make the comparison as fair as possible, we used the published protocols as a starting point for adapting each predictor to CLN025. Although we evaluated the predictors on the same held-out peptides within each task, their relative performance may depend in part on these training choices.^34^

## 4 Discussion and Conclusions

In this study, we investigated whether incorporating information from short MD trajectories initialized within the conformational states of interest could improve the accuracy of free-energy difference predictions in complex molecules for a given amount of labeled data. In particular, we sought to determine whether extending conformational sampling across multiple temperatures could further enhance predictive accuracy.

Our results demonstrate that even at a single temperature, incorporating dynamical information from short MD trajectories substantially improves predictions of folding stability relative to those based on static structures alone. For CLN025 and its point mutants, distributing a fixed simulation budget of 200 ns per peptide across ten temperatures led to a further improvement in predictive accuracy (Figure 2a,b).

Notably, most of the improvement was already achieved when reference free energies were available only at the target temperature. For the same multitemperature trajectories, incorporating reference free energies at the remaining nine temperatures yielded only a modest additional improvement (SI Section 2.2, Figure S2). These findings suggest that the temperature dependence of fluctuations in structural and energetic descriptors carries valuable information about the underlying free-energy landscape of each peptide. Exploiting this information may therefore provide a route toward more data-efficient learning of free-energy differences between conformational states.

Despite not relying on large-scale pretraining on other proteins, MT-dG achieved the lowest observed MAE across all three benchmark comparisons (Table 1). This performance was achieved using only structural descriptors and potential energies extracted from short MD simulations of CLN025 and its point mutants. Incorporating additional chemical and sequence-based descriptors may further enhance predictive accuracy.

Future work will focus on extending MT-dG to increasingly complex biomolecular systems. Of particular interest is its application to sequence engineering, where the ability to identify mutations that selectively stabilize specific conformational states relative to others could facilitate the rational design of biomolecular function.

## 5 Computational details

### 5.1 Autoencoder architecture and training

The autoencoder processes each frame independently, without explicit information about sequence identity, simulation temperature, temporal order or reference free energies. Representing each torsion by its sine and cosine resulted in 105 input features. The encoder maps these features to eight latent coordinates through two fully connected hidden layers of 256 and 128 units, respectively. The decoder follows the reverse architecture to reconstruct the original descriptors. Both networks use SiLU activation functions in the hidden layers. We trained the autoencoder by minimizing the weighted squared reconstruction error using the AdamW optimizer. Training duration was selected based on the reconstruction error on the validation set. Following training, the encoder weights were frozen and used to generate the latent representations supplied to the predictor NN. Further optimization details are provided in SI Section 1.3.

### 5.2 Training and testing the predictor NN

We partitioned the WT and 37 point mutants into eight groups and performed eight-fold cross-validation, with each group serving as the held-out test set in turn. All trajectories and reference free energies for a given peptide were assigned to the same group across all ten temperatures. For the full-data comparison, 25–26 peptides were used for training and another eight for validation, with model hyperparameters and training duration selected based on the validation mean squared error (MSE). Following model selection, the model was retrained on the combined training and validation sets (33–34 peptides) and evaluated on the remaining four or five held-out peptides. At each training stage, input normalization and autoencoder training were performed exclusively using the peptides in the corresponding training set. For the final prediction, we averaged the results from nine models (three encoder initializations crossed with three predictor initializations). For the selection experiment with eight labeled mutants, we used the shared encoder described in SI Section 3.4 and averaged predictions from three predictor initializations per panel. A representative example of the evolution of the training and validation errors during model training is provided in SI Section 1.3 (Figure S1). We implemented the neural networks in PyTorch. SI Section 1.1 describes the evaluation procedure and SI Sections 1.3–1.5 describe optimization, normalization and model selection.

### 5.3 Molecular Dynamics Simulations

Molecular dynamics simulations used GROMACS^35^ with the CHARMM22* force field^36^ and TIP3P water^37^ under periodic boundary conditions. We used the same force field and water model as in the parallel-tempering simulations that supplied the reference folding free energies.^27^ Peptides were solvated in dodecahedral boxes with 1.0 nm solute padding, neutralizing counterions and 0.15 M NaCl. Systems underwent 100 ps each of position-restrained NVT and NPT equilibration, with pressure maintained at 1 bar using the Parrinello–Rahman barostat.^38^ Folded-start trajectories began from the equilibrated structures. Unfolded starts were prepared by restraining the terminal end-to-end distance to 2.5 nm; this restraint was removed for production. Production trajectories were run for 10 ns at 340–520 K in 20 K increments, using the NVT ensemble, a 2 fs timestep and a velocity-rescaling thermostat.^39^ Hydrogen-containing bonds were constrained with LINCS.^40^ Electrostatics used particle-mesh Ewald,^41^ with 1.0 nm real-space and Lennard–Jones cutoffs.

We sampled frames every 10 ps and reconstructed each peptide across periodic boundaries before calculating structural descriptors. For each frame, we measured the 28 distances between backbone centers of residue pairs separated by at least three positions in the sequence. We also recorded 34 torsions, eight bend angles and the potential energy of the full solvated system. SI Section 1.2.1 defines the molecular descriptors.

### 5.4 Reference free energies

For targets from 340 to 520 K, we used the parallel-tempering reference value when available and linearly interpolated between neighboring reference temperatures otherwise.^27^ To obtain reference mutation effects at 300 K, we fitted a constant-heat-capacity curve to each peptide’s reference folding free energies^42^ and subtracted the extrapolated wild-type value from each extrapolated mutant value.

## Acknowledgments

The authors acknowledge support from the Israel Science Foundation (ISF) under grant number 1181/24.

## Data and code availability

https://github.com/MendelsResearchGroup/mt-dg

## Notes

https://github.com/MendelsResearchGroup/mt-dg

### Competing Interest Statement

The authors have declared no competing interest.

