## Supporting Information. for "Learning Conformational Free-Energy Differences from Short Multitemperature Molecular Dynamics Simulations"

E-mail: danmendels@technion.ac.il


#### 1 Computational methods

##### 1.1 Reference labels and evaluation

Reference folding free energies for CLN025 (YYDPETGTWY) and its 37 point mutants were supplied for this study.[S1] Mutation labels use residue indices 0–9 from the N-terminus. We retained original grid values and linearly interpolated between neighbors at 340–520 K in 20 K steps. The molar convention is $\Delta G = -RT \ln(P_F/P_U)$. We assigned all ten temperatures for each peptide to the same cross-validation fold, yielding one held-out ensemble prediction per peptide at each temperature. We computed $R^2$ across WT and the 37 point mutants at each temperature and averaged the ten scores equally.

Coordinates and energies were saved every 1 ps and sampled every 10 ps. Original runs include time zero (1,001 frames). Independent replicas use 1,000 frames from 10 ps to 10 ns and independent velocity and thermostat seeds. Production budgets exclude preparation and reference-label generation.

#### 1.2 Descriptors and architecture

##### 1.2.1 Molecular descriptors

For each frame, we calculated the 28 distances between the geometric centers of the backbone atoms, including backbone hydrogens, for all residue pairs $i, j$ with $j - i \geq 3$. The 34 torsions comprised nine each of the backbone dihedrals $\phi$, $\psi$ and $\omega$, and seven dihedrals defined by four consecutive backbone centers of mass. We calculated each center of mass using the N, $C_\alpha$, C and O atoms of one residue. Each of the eight bend angles was defined by three consecutive centers of mass. Encoding each torsion by its sine and cosine and including the potential energy of the entire solvated system gave 105 AE inputs. We did not include explicit water-contact counts.

##### 1.2.2 Free-energy predictor

The frame network maps the eight latent coordinates and scaled source temperature $\tau(T)$ to $w$ features. For each trajectory pair, we compute their componentwise mean $\mu$ and variance $v$ over all frames from both starts. A neural network combines these statistics into one summary per pair. Temperature-conditioned attention forms a weighted average of the summaries, which the predictor uses together with the target temperature to estimate $\Delta G$. Hidden layers use SiLU.

For Figure 2a,b, each predictor was trained using labels at one target temperature. Both trajectory models used ten summaries per peptide. The single-temperature model kept one summary per folded/extended replica pair at the target temperature. The multitemperature model used one folded/extended pair per simulation temperature. The model trained on labels at all ten temperatures also used one summary per trajectory pair.

#### 1.3 Optimization

The AE uses AdamW (learning rate $10^{-3}$, weight decay $10^{-5}$), batches of 1024 and at most 3000 epochs, with gradient clipping at norm 10. Each epoch samples 64 frames per run; validation uses 128 evenly spaced frames. Reconstruction checks occur at epoch 1 and every ten epochs; ReduceLROnPlateau halves the learning rate after ten unimproved checks, and early stopping allows 300 epochs without improvement. Refit replays the selected duration and learning-rate schedule with freshly fitted scales and weights. Distance coordinates have reconstruction weights $1/(3 \times 28)$, each sine/cosine torsion coordinate and bend $1/(3 \times 42)$, and energy $1/3$. Errors are normalized by training-set spreads, with wrapped torsion spreads for angular coordinates.

Each predictor epoch takes one AdamW step over all peptides in the training set, sampling frames independently per trajectory and clipping the gradient norm at 5. Evaluation uses every cached frame. We crossed AE and predictor seeds $\{0, 1, 2\}$.

#### 1.4 Normalization

We standardized AE inputs on fitting frames and latent coordinates across training peptides, temperatures and starts, clipping the latter to $[-10, 10]$. We scaled labels separately at each

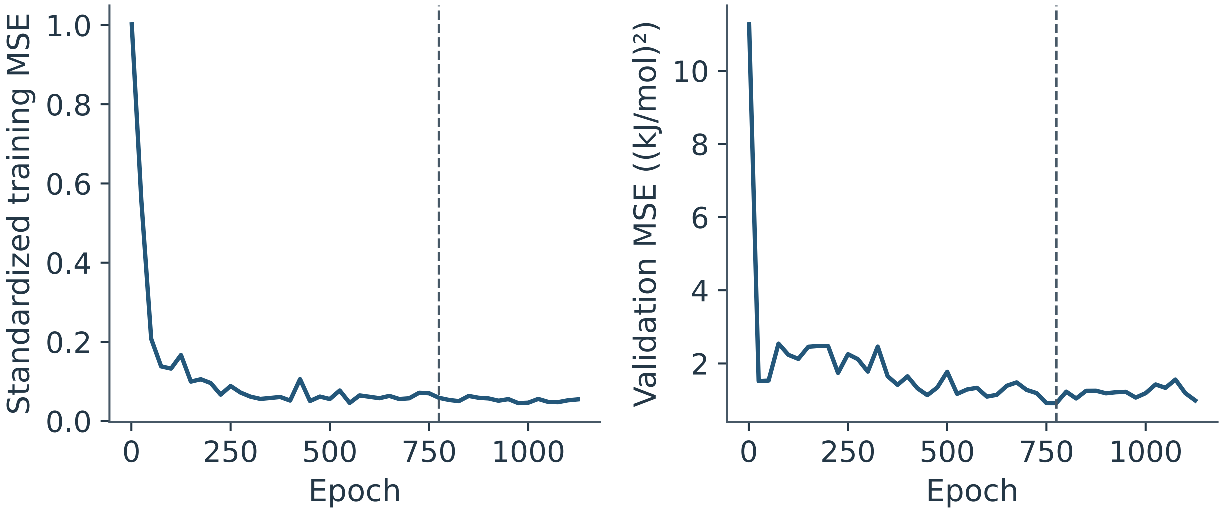


**Figure S1:** Example optimization history for MT-dG. Left: sampled training MSE in standardized target units, with dropout active. Right: validation MSE in $(\mathrm{kJ\,mol^{-1}})^2$, evaluated using all cached frames. Dashed lines mark the validation-selected epoch used to set refit duration. The panels have different scales and are not a direct measure of the generalization gap.

target and evaluated validation MSE in physical units. At refit, we recomputed all scales on the combined training and validation sets. Both source and target temperatures use $(T - 430)/\sigma_T$, with $\sigma_T$ the population standard deviation of the ten-temperature grid.

#### 1.5 Hyperparameter selection

When training labels were restricted to the target temperature, we selected settings separately for each target. We screened 17 configurations varying hidden layer width, dropout, learning rate, weight decay and the number of frames sampled per trajectory. We used one encoder and one predictor initialization for this screen and retained the baseline and the two alternatives with the lowest validation MSE.

We evaluated each of the three configurations using three independently trained encoders. For each encoder, we averaged predictions from three predictor initializations before computing the validation MSE. We selected the configuration with the lowest mean validation MSE across encoders. With these settings fixed, we selected the stopping epoch separately for each of the nine models by evaluating validation MSE on all frames, then refitted each model on the combined training and validation sets. Component ablations used the same training duration as the corresponding MT-dG model.

### 2 Additional prediction results

#### 2.1 Static structure control

For Figure 2a,b, we used the same energy-minimized folded structure of each peptide at all ten target temperatures. Before equilibration, we minimized each solvated system by steepest descent in GROMACS to a maximum force below 500 kJ $mol^{-1}$ $nm^{-1}$. We calculated the MT-dG descriptors (Section 1.2.1) at the final minimization step.

For each fold and target temperature, we compared 36 multilayer perceptron (MLP) configurations using only labels at that temperature. Inputs comprised distances, angles or both, with or without potential energy, and were scaled using the training set. We varied the hidden layers (one or two, 4–16 units each), activation (tanh or ReLU) and L2 penalty. We selected the configuration with the lowest validation MSE after averaging predictions over nine seeds, then refitted the nine MLPs on the combined training and validation sets and averaged their held-out predictions. For comparison, training the MT-dG autoencoder and predictor on the same static structures using the single-temperature predictor settings gave a mean within-temperature $R^2$ of $-0.095$.

#### 2.2 Effect of training-label temperature

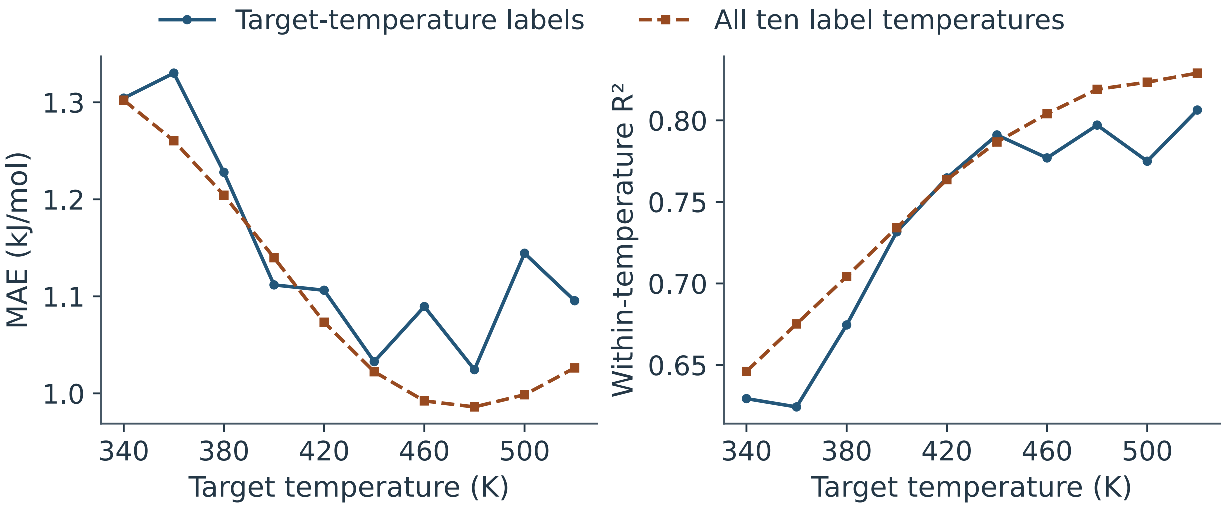


**Figure S2: Effect of training labels on MT-dG accuracy.** Using the same multitemperature trajectories, we trained either a separate predictor for each target using only labels at that temperature or one predictor using labels at all ten temperatures.

#### 2.3 Mutation-position holdout

Each of seven folds tested all mutations at one position, validated on the next and trained on the remaining positions plus WT (25–30 training, 4–8 validation and 4–8 test mutants). Test positions were excluded from scaling, AE fitting, predictor selection and refitting. We used 200 ns of trajectories per peptide, an 8D AE and reference labels at all ten temperatures. Within each fold, we screened 17 predictor settings, compared three finalists by validation MSE and refitted the nine ensemble members on the combined training and validation sets.

Across 37 point mutants, position holdout gave a mean within-temperature $R^2$ of 0.488 and an MAE of 1.668 kJ $mol^{-1}$, compared with 0.759 and 1.105 kJ $mol^{-1}$ for the same mutants under the original splits. Both position coverage and partition sizes changed.

#### 2.4 Prediction errors

For Figure 2a,b, we estimated 95% bootstrap intervals for paired differences in accuracy by resampling the 38 peptides with replacement 10,000 times. We kept the predictions fixed and resampled each peptide's ten temperatures together across all three models. In each resample, we averaged the differences across temperatures.

Compared with static structures, target-temperature trajectories increased mean within-temperature $R^2$ by 0.226 ($-0.116$ to 0.802) and reduced MAE by 0.422 kJ $mol^{-1}$ ($-0.116$ to 0.972). Both intervals included zero. Distributing the same simulation time across ten temperatures further increased mean $R^2$ by 0.261 (0.158 to 0.413) and reduced MAE by 0.509 kJ $mol^{-1}$ (0.250 to 0.764).

T7G accounted for 22.5% of the total squared error for single-temperature trajectories and 22.3% for MT-dG in Figure 2a,b. Omitting T7G from scoring increased the mean $R^2$ gain from static structure to single-temperature trajectories from 0.226 to 0.396. The gain from single-temperature trajectories to MT-dG changed from 0.261 to 0.251.

When trained on labels at all ten temperatures, MT-dG underestimated T7G's $\Delta G$ at every temperature. Its reference $\Delta G$ exceeded the fitting range at nine. T7G also sampled a local backbone angle ($60^\circ \leq \phi < 120^\circ$ at the mutation site) in 32.8% of frames, compared with at most 5.0% for fitting mutants at that site. Y9G also had an unusual local angle distribution, yet its MAE was 0.31 kJ $mol^{-1}$. An unusual angle distribution alone therefore does not explain T7G's error.

### 3 Sources of predictive information

#### 3.1 Descriptor ablations

Table S1: Descriptor and latent-dimension ablations. Full denotes distances, angles and energy. All models used training labels at all ten temperatures and the predictor settings of the MT-dG model in Figure S2. $\Delta$MAE is the paired change relative to MT-dG with a 95% mutant-bootstrap interval. MAE and $\Delta$MAE are in kJ $mol^{-1}$.

| Input | AE dim. | $R^2$ | MAE | $\Delta$MAE [95% interval] |
|---|---:|---:|---:|---:|
| MT-dG (distances + angles + energy) | 8 | 0.759 | 1.101 | 0 (reference) |
| Distances | 8 | 0.685 | 1.152 | +0.052 [-0.181, +0.286] |
| Angles | 8 | 0.605 | 1.502 | +0.402 [+0.132, +0.692] |
| Energy | 8 | 0.125 | 2.386 | +1.286 [+0.841, +1.725] |
| Distances + angles | 8 | 0.673 | 1.232 | +0.131 [-0.069, +0.343] |
| Distances + energy | 8 | 0.692 | 1.177 | +0.077 [-0.130, +0.276] |
| Angles + energy | 8 | 0.611 | 1.539 | +0.439 [+0.210, +0.677] |
| Distances + angles + energy | 4 | 0.671 | 1.376 | +0.275 [+0.027, +0.537] |
| Distances + angles + energy | 16 | 0.630 | 1.386 | +0.285 [+0.062, +0.522] |
| Full + HLDA $\lambda$ | 8 | 0.729 | 1.229 | +0.128 [-0.019, +0.293] |
| Full + water + HLDA $\lambda$ | 4 | 0.593 | 1.477 | +0.377 [+0.028, +0.745] |
| Full + water | 8 | 0.559 | 1.532 | +0.432 [+0.162, +0.718] |
| Full + water + HLDA $\lambda$ | 8 | 0.578 | 1.556 | +0.455 [+0.197, +0.727] |
| Full + water + HLDA $\lambda$ | 16 | 0.542 | 1.669 | +0.568 [+0.338, +0.811] |

With distances alone, mean within-temperature $R^2$ was 0.685 and MAE was 1.152 kJ $mol^{-1}$. All configurations used 200 ns per peptide, eight folds and nine ensemble members. Each descriptor set had its own partition-specific AE. Additional controls used twelve water-contact counts or a training-standardized $\log(1 + \lambda)$ from HLDA on two structural clusters pooled across starts at each source temperature.

For each ablation we refit the predictor using the fold-specific settings of the multitemperature model trained on labels at all ten temperatures (Figure S2) and the validation-selected training duration of the corresponding ensemble member. We kept the same eight splits, ten temperatures and three encoder and three predictor seeds. For each peptide we averaged the paired change in absolute error over the ten temperatures, then resampled the 38 peptides together with their paired errors 10,000 times to obtain the intervals in Table S1.

#### 3.2 Starting conformations

At each of ten temperatures, each single-start model used the original 10 ns run and a second run with the same starting coordinates and velocities, a different thermostat seed and no extra equilibration. These models retained the full model's folds, all ten label temperatures, frozen AEs trained on both starts, and nine members. Each matched refit retained the previously selected learning rate and used validation MSE to select its stopping epoch.

Table S2: Held-out MT-dG accuracy by starting conformation. All models used 200 ns per peptide and training labels at all ten temperatures. We averaged the nine predictions before scoring the ensemble. For comparison, we also scored each model separately and averaged the nine scores. All values are means across the ten target temperatures.

| Starts used | Scoring | $R^2$ | MAE (kJ mol$^{-1}$) |
| --- | --- | ---: | ---: |
| Both | Ensemble | 0.759 | 1.101 |
| Both | Mean of individual scores | 0.647 | 1.369 |
| Folded only | Ensemble | 0.711 | 1.249 |
| Unfolded only | Ensemble | 0.506 | 1.620 |

#### 3.3 Simulation temperature and training-set size

In the training-size comparison, each start contributed 10, 5, 2 or 1 distinct 10 ns runs per source temperature, respectively, giving 200 ns per peptide. The nested sets used 340 K alone, then 340/520 K, then 340/380/420/460/520 K, then all ten. Every cell used labels and predictions at all ten targets. We retained ten separate folded/extended trajectory-pair summaries per peptide, one for each pair of runs. In Figure 2a,b the single source instead matched each target.

We averaged two nested draws at each initial training size (4, 8, 12, 16 or 20 peptides) and used one draw for the full set (25–26). Adding eight validation peptides at refit gave the final counts plotted. Each cell retained the settings previously selected on validation data. We used validation MSE to select the stopping epoch for each new fit. The full-data, ten-source cell reuses the all-label multitemperature predictions shown in Figure S2.

The full training set at 340 K in Figure 2d,e included one original trajectory pair and nine independent replica pairs. The 340 K row in Table S3 used ten independent replica pairs and separately selected hyperparameters. The corresponding mean within-temperature $R^2$ values were 0.285 and 0.296, respectively.

Table S3: Held-out $R^2$ by simulation temperature and prediction target. Each model used 200 ns per peptide, training labels at all ten temperatures and the same held-out peptides. The diagonal gives the held-out $R^2$ when the simulation and prediction temperatures coincide. Figure 2b shows the corresponding comparison using training labels only at the target temperature.

| | Target temperature (K) | | | | | | | | | | |
|---|---|---|---|---|---|---|---|---|---|---|---|
| Source (K) | 340 | 360 | 380 | 400 | 420 | 440 | 460 | 480 | 500 | 520 | Mean |
| 340 | 0.156 | 0.190 | 0.226 | 0.260 | 0.292 | 0.327 | 0.349 | 0.366 | 0.386 | 0.406 | 0.296 |
| 360 | 0.327 | 0.355 | 0.380 | 0.405 | 0.429 | 0.452 | 0.465 | 0.477 | 0.489 | 0.491 | 0.427 |
| 380 | 0.242 | 0.277 | 0.310 | 0.346 | 0.377 | 0.409 | 0.429 | 0.447 | 0.472 | 0.489 | 0.380 |
| 400 | 0.292 | 0.334 | 0.383 | 0.426 | 0.471 | 0.517 | 0.551 | 0.586 | 0.619 | 0.644 | 0.482 |
| 420 | 0.386 | 0.419 | 0.455 | 0.485 | 0.513 | 0.534 | 0.544 | 0.552 | 0.558 | 0.561 | 0.501 |
| 440 | 0.420 | 0.474 | 0.521 | 0.569 | 0.616 | 0.656 | 0.687 | 0.710 | 0.729 | 0.745 | 0.613 |
| 460 | 0.318 | 0.358 | 0.402 | 0.445 | 0.482 | 0.520 | 0.546 | 0.566 | 0.586 | 0.603 | 0.483 |
| 480 | 0.253 | 0.308 | 0.360 | 0.415 | 0.465 | 0.512 | 0.546 | 0.574 | 0.601 | 0.624 | 0.466 |
| 500 | 0.159 | 0.212 | 0.267 | 0.326 | 0.377 | 0.423 | 0.462 | 0.492 | 0.523 | 0.549 | 0.379 |
| 520 | 0.354 | 0.394 | 0.433 | 0.470 | 0.505 | 0.533 | 0.556 | 0.576 | 0.595 | 0.611 | 0.503 |
| All ten | 0.646 | 0.675 | 0.704 | 0.734 | 0.764 | 0.787 | 0.804 | 0.819 | 0.823 | 0.829 | 0.759 |

#### 3.4 Selection of labeled mutants

Across 24 draws, we compared random selection with sampling one mutant at each of the seven sites before adding an eighth. A third strategy selected structurally representative mutants within sites. All strategies used the original 200 ns per peptide and a shared encoder pretrained on unlabeled trajectories from WT and all 37 point mutants. Each panel included reference $\Delta G$ values at all ten temperatures for each of eight mutants (80 values). Six mutants supplied training labels and two supplied validation labels. We retained the settings previously selected for each panel and used validation MSE to choose the stopping epoch of each new fit. We refit on all eight and averaged predictions from three predictor initializations. For each draw, we scored all strategies on the same 20–24 peptides omitted by all three panels, including WT, then averaged the scores over draws. Selecting structurally representative mutants gave mean $R^2 = 0.147$ and MAE 2.16 kJ $mol^{-1}$.

### 4 Comparison with published stability predictors

#### 4.1 Benchmarking protocol

For the 340 K comparisons, we used only labels at that temperature and held out the same peptides across methods within each task (Table S4).

To isolate the contribution of pretrained task weights, we froze the feature encoders of IFUM and ThermoMPNN and trained each task network from either released or randomly initialized weights. In a separate control, we selected the initialization with the lower validation MSE in each fold.

For each network, we tested 20 combinations of learning rate and weight decay with nine members each. Within each fold, validation MSE determined the settings and training duration, including whether to retain the released weights unchanged. We then refitted on the combined training and validation sets.

#### 4.2 Prediction of folding free energies ($\Delta G$)

We compared MT-dG and IFUM at 340 K for WT and the 37 point mutants. IFUM[S2] represented each peptide by its sequence and one folded structure using ProtT5 and ESM-IF1. Following the released implementation,[S3] we used carbonyl carbon coordinates and trained all eleven layers of the task network with the published loss. We replaced the fixed thermal energy of 0.58 kcal $mol^{-1}$ with $RT$ at 340 K and reversed the sign of the predicted unfolding free energies for scoring.

#### 4.3 Mutation-induced changes in folding free energy ($\Delta\Delta G$)

At 340 K, we compared MT-dG with ThermoMPNN, PROSTATA and RaSP on the 37 point mutants. For MT-dG, we selected among six configurations by validation MSE. Only ThermoMPNN included WT in training, with a mutation effect of zero.

ThermoMPNN[S4] used the WT structure and the identity of each substitution. We trained its attention and output layers on frozen ProteinMPNN features to predict $\Delta\Delta G$.

We trained PROSTATA and RaSP separately on the 340 K mutation effects and the extrapolated 300 K values (Section 4.4). After selecting settings and training duration by validation MSE, we refitted each model on 32–33 mutants per fold.

For PROSTATA, we initialized new prediction heads and averaged predictions from five fine-tuned ESM-2 models. We compared the authors’ notebook protocol,[S5] which updates only the last three transformer blocks in the outer-product model, with updating all blocks in all five models.[S6] A third protocol fixed the learning rate at $10^{-5}$ for three epochs without validation-based selection.

For RaSP,[S7] we froze the cavity encoder and trained ten stability networks from scratch on the local structure and mutation identity. We minimized the absolute error on Fermi-transformed targets.

#### 4.4 Extrapolation of reference free energies to 300 K

To estimate folding free energies at 300 K, we fitted a constant-heat-capacity model[S8] to all 25 reference values for each peptide (340–540.47 K),

$$\Delta G(T) = a + b(T - T_r) + c\left[(T - T_r) - T\ln(T/T_r)\right], \qquad T_r = 400\ \text{K}. \tag{1}$$

We subtracted the extrapolated WT value from each mutant value, so positive $\Delta\Delta G$ indicates destabilization.

We tested extrapolation within the sampled range by fitting the highest 20 temperatures and predicting the lowest five. The constant-heat-capacity, quadratic and linear fits gave $\Delta G$ MAEs of 0.243, 0.297 and 1.085 kJ $mol^{-1}$, respectively. At 300 K, mutation effects from the first two fits differed by 0.050 kJ $mol^{-1}$ on average. Rescoring the same predictions with either alternative fit preserved the improvement from training PROSTATA and RaSP on CLN025. This check addresses sensitivity to the fit, leaving uncertainty in the force field and reference populations unresolved.

#### 4.5 Evaluation of stability predictors at 300 K

We trained MT-dG directly on the extrapolated 300 K mutation effects using the same eight folds and 340–520 K trajectories as in the 340 K comparison. No additional simulations were required at 300 K.

For PROSTATA[S6] and RaSP,[S7] we compared the models trained on the same extrapolated labels with their released versions. Neither predictor takes temperature as input. We averaged the five PROSTATA predictions and reversed their sign to report folding $\Delta\Delta G$. For RaSP, we used the lower median of ten predictions and inverted the Fermi transformation.

For FoldX 5.1,[S9] we repaired the WT structure with RepairPDB and averaged five BuildModel runs at 300 K, pH 7 and 0.05 M ionic strength. Rosetta 3.15 does not take temperature as input. Starting from the lowest-energy structure among 20 unconstrained WT relaxations, we averaged three Cartesian-ddG calculations[S10] with ref2015_cart[S11] and a 9 Å cutoff. We multiplied the scores by 4.184/2.94 to obtain kJ $mol^{-1}$.[S12]

#### 4.6 Benchmark results

The 95% intervals in Table S4 use 10,000 paired bootstrap samples of the held-out peptides, keeping the reference curves and fitted models fixed.

Table S4: Benchmark scores and paired MAE differences by target. All 340 K comparisons used only 340 K labels for training. $\Delta$MAE is the MAE of MT-dG minus that of the comparator. Negative values favor MT-dG. MAEs, differences and their 95% mutant-bootstrap intervals are in kJ mol$^{-1}$.

| Model | $R^2$ | MAE | 95% interval | $\Delta$MAE | 95% interval |
|---|---:|---:|:---:|---:|:---:|
| **340 K, Folding $\Delta G$** | | | | | |
| MT-dG | 0.629 | 1.304 | [0.94, 1.68] | — | — |
| IFUM / fine-tuned | −0.035 | 2.264 | [1.71, 2.87] | −0.96 | [−1.48, −0.47] |
| IFUM / validation-selected init. | −1.058 | 3.125 | [2.31, 4.01] | −1.82 | [−2.66, −1.08] |
| IFUM / fresh task network | −2.113 | 4.007 | [3.03, 5.00] | −2.70 | [−3.63, −1.83] |
| **340 K, Mutation $\Delta\Delta G$** | | | | | |
| MT-dG | 0.627 | 1.250 | [0.87, 1.66] | — | — |
| PROSTATA / notebook | 0.449 | 1.615 | [1.20, 2.10] | −0.36 | [−0.78, 0.05] |
| PROSTATA / end-to-end | 0.383 | 1.667 | [1.23, 2.21] | −0.42 | [−0.86, 0.02] |
| PROSTATA / fixed recipe | 0.327 | 1.772 | [1.30, 2.31] | −0.52 | [−0.99, −0.06] |
| RaSP / locally trained | 0.246 | 1.896 | [1.42, 2.45] | −0.65 | [−1.14, −0.17] |
| ThermoMPNN / validation-selected init. | 0.247 | 1.927 | [1.45, 2.47] | −0.68 | [−1.20, −0.18] |
| ThermoMPNN / fresh task network | 0.157 | 1.947 | [1.41, 2.56] | −0.70 | [−1.26, −0.18] |
| ThermoMPNN / fine-tuned | 0.261 | 2.004 | [1.56, 2.50] | −0.75 | [−1.27, −0.24] |
| **300 K, Mutation $\Delta\Delta G$ (extrapolated)** | | | | | |
| MT-dG | 0.488 | 1.492 | [1.06, 1.99] | — | — |
| PROSTATA / notebook | 0.423 | 1.685 | [1.26, 2.18] | −0.19 | [−0.64, 0.25] |
| PROSTATA / end-to-end | 0.318 | 1.785 | [1.32, 2.36] | −0.29 | [−0.73, 0.16] |
| PROSTATA / fixed recipe | 0.259 | 1.823 | [1.31, 2.41] | −0.33 | [−0.79, 0.14] |
| RaSP / locally trained | 0.160 | 2.035 | [1.54, 2.65] | −0.54 | [−1.04, −0.04] |
| PROSTATA / released | −0.703 | 2.956 | [2.22, 3.77] | −1.46 | [−2.28, −0.69] |
| FoldX | −0.823 | 3.330 | [2.67, 4.03] | −1.84 | [−2.61, −1.09] |
| RaSP / released | −1.152 | 3.404 | [2.58, 4.27] | −1.91 | [−2.81, −1.02] |
| Rosetta Cartesian-ddG | −3.188 | 4.012 | [2.69, 5.55] | −2.52 | [−4.09, −1.13] |

(S3) HParklab, IFUM: Released Implementation. https://github.com/HParklab/IFUM/

tree/383d8233990c899b3bb88e276a90375dea4b0311, Commit 383d823; accessed November 12, 2026.

(S4) Dieckhaus, H.; Brocidiacono, M.; Randolph, N. Z.; Kuhlman, B. Transfer Learning to Leverage Larger Datasets for Improved Prediction of Protein Stability Changes. *Proc. Natl. Acad. Sci. U.S.A.* **2024**, *121*, e2314853121.

(S5) AIRI Institute, PROSTATA: Ensemble Training Notebook. https://github.com/AIRI-Institute/PROSTATA/blob/main/04.train_final_ensemble.ipynb, Accessed November 22, 2026.

(S6) Umerenkov, D.; Nikolaev, F.; Shashkova, T. I.; Strashnov, P. V.; Sindeeva, M.; Shevtsov, A.; Ivanisenko, N. V.; Kardymon, O. L. PROSTATA: A Framework for Protein Stability Assessment Using Transformers. *Bioinformatics* **2023**, *39*, btad671.

(S7) Blaabjerg, L. M.; Kassem, M. M.; Good, L. L.; Jonsson, N.; Cagiada, M.; Johansson, K. E.; Boomsma, W.; Stein, A.; Lindorff-Larsen, K. Rapid Protein Stability Prediction Using Deep Learning Representations. *eLife* **2023**, *12*, e82593.

(S8) Becktel, W. J.; Schellman, J. A. Protein Stability Curves. *Biopolymers* **1987**, *26*, 1859–1877.

(S9) Schymkowitz, J.; Borg, J.; Stricher, F.; Nys, R.; Rousseau, F.; Serrano, L. The FoldX Web Server: An Online Force Field. *Nucleic Acids Res.* **2005**, *33*, W382–W388.

(S10) Frenz, B.; Lewis, S. M.; King, I.; DiMaio, F.; Park, H.; Song, Y. Prediction of Protein Mutational Free Energy: Benchmark and Sampling Improvements Increase Classification Accuracy. *Frontiers in Bioengineering and Biotechnology* **2020**, *8*, 558247.

(S11) Park, H.; Bradley, P.; Greisen, P., Jr.; Liu, Y.; Mulligan, V. K.; Kim, D. E.; Baker, D.; DiMaio, F. Simultaneous Optimization of Biomolecular Energy Functions on Features from Small Molecules and Macromolecules. *Journal of Chemical Theory and Computation* **2016**, *12*, 6201–6212.

(S12) Rosetta Commons, Cartesian ddG Application. https://docs.rosettacommons.org/docs/latest/cartesian-ddG, Accessed November 2, 2026.
